# Recovery of Independent Stepping with Combination Therapy after Severe Spinal Cord Injury

**DOI:** 10.64898/2026.12.03.765628

**Authors:** Yazi D. Al’joboori, Kinon Chen, Ben Stevens, Calvin C. Smith, Samit Chakrabarty, James W. Fawcett, Elizabeth M. Muir, Ronaldo M. Ichiyama

## Abstract

Despite progress and a multitude of promising interventions, substantial sensorimotor recovery following severe spinal cord injury remains elusive. We herein report the unprecedented recovery of unassisted locomotor function after severe contusion injury to the spinal cord following combination treatment of epidural electrical stimulation (ES), locomotor training (TR) and Lentiviral-Chondroitinase ABC (LV-ChABC). Adult rats (n= 50, 250g) received a severe contusion injury (250kdyn, Infinite Horizon Impactor) between thoracic segments T9-10. LV-ChABC or saline was injected just rostral and caudal to the lesion site immediately following injury. Daily TR under ES (body-weight support system over a treadmill) was initiated 7 days post injury and lasted for 8 weeks. Locomotor function was tested in the open field weekly and on the treadmill at the end of training. We recorded motor evoked potentials in hindlimb muscles from cortical stimulation at the end of locomotor training. Individual treatments alone did not result in significant functional improvements. However, the combination of ES and TR resulted in significantly improved locomotor function with recovery of independent (no stimulation), weight supported stepping. Addition of LV-ChABC further refined some kinematics parameters. Interestingly, rats receiving LV-ChABC and ES without TR displayed the least amount of functional recovery. Locomotor recovery was not associated with recovery of corticospinal pathways but with 5-HT and primary afferent fibre (Ia) sprouting. Our results show that enhanced plasticity enabled by different interventions, LV-ChABC and ES in our case, is effective for functional recovery when guided by rehabilitation. These findings have important implications for clinical translation.

## Introduction

Epidural electrical stimulation (ES) of the lumbar spinal cord has been shown to improve motor function in rodents with complete spinal transection (Ichiyama et al., 2005; Gerasimenko et al., 2007; Ichiyama et al., 2008b), severe contusion (Asboth et al., 2018; Kathe et al., 2022) and in humans with severe clinically complete lesions (Harkema et al., 2011; Angeli et al., 2018; Gill et al., 2018). Although encouraging, recovery was not complete and did not translate into unassisted over-ground stepping in the absence of stimulation. Further development is necessary to achieve more stable and permanent recovery.

The expression of chondroitin sulphate proteoglycans (CSPGs) molecules that inhibit axon regeneration and plasticity in general, are upregulated in the spinal cord after injury (Davies et al., 1999; Lemons et al., 1999) and with exercise training in the neurologically intact (Smith et al., 2015) and completely transected spinal cord (Al’joboori et al., 2020). CSPGs are enriched in the glial scar that forms around a spinal lesion (Tran et al., 2018) and in perineuronal nets (PNNs) enveloping some neurones (Celio et al., 1998; Carulli et al., 2016). The upregulation of CSPGs seen with exercise training and rehabilitation could potentially be restricting synaptic plasticity, axonal regeneration and further functional recovery (McKeon et al., 1991; Smith et al., 2015). Chondroitinase ABC (ChABC) is a bacterial enzyme that degrades glycosaminoglycan side chains of CSPGs (Gilbert et al., 2005; Galtrey and Fawcett, 2007). By doing so, ChABC has been shown to encourage axonal regeneration and enhance plasticity in animal models of SCI when delivered around the glial scar (Davies et al., 1997; Moon et al., 2001; Bradbury et al., 2002). Consistent with this view, others have demonstrated the efficacy of ChABC when delivered via lentiviral (LV-ChABC) and adeno-associated viral vectors (AAV-ChABC) in promoting repair/regeneration when compared to both saline (Zhao et al., 2011) and LV-GFP orAAV-GFP (Bartus et al., 2014; Burnside et al., 2018) controls by allowing the mammalian cells to produce active ChABC locally to the site of injection continuously after delivery (Bosch et al., 2012).

Combining the use of physical rehabilitation with short-acting plasticity enhancement (ChABC enzyme, 1 intraspinal and 5 i.t. injections over 10 days), has been shown to support forelimb recovery of function following mild cervical SCI (Garcia-Alias et al., 2009; Wang et al., 2011). However, the use of ChABC combined with a long-term rehabilitation training strategy under epidural electrical stimulation in a severe model of SCI affecting the lower limbs is yet to be investigated. As stated previously, recovery of stepping with ES and daily rehabilitation was only observed in the presence of ES following complete spinal transection. Therefore, it is possible that the activity of a plasticity enhancing therapy may enhance this effect. Specifically, the interaction between ES and CSPGs following severe SCI is unknown. We hypothesize that an enhanced digestion of CSPGs, associated with both the lesion scar and perineuronal nets (Golgi, 1893; McKeon et al., 1991; Fawcett and Asher, 1999), by the local increase of ChABC (Bradbury et al., 2002; Kwok et al., 2008; Garcia-Alias et al., 2009; Wang et al., 2011) could potentiate functional recovery afforded by ES and guided locomotor training.

The current study is the first to investigate the effects of combing a plasticity enhancing intervention with ES and locomotor training. Clinically, most cases of traumatic SCI are a result of contusion or compression of the cord, resulting in an anatomically incomplete lesion. We used a well-established and clinically relevant method to induce a severe contusion at thoracic level T9/10 (Infinite Horizon Impactor, 250 kdyn) (Kwon et al., 2010). Given previous evidence, we hypothesized that the full combination would result in the greatest functional recovery in a synergistic manner as a result of plasticity of both descending and segmental spinal circuits.

## Materials and Methods

### Animals

Adult female Sprague Dawley rats (n = 50; 200 g, Charles River) were housed under a 12 h light/dark cycle with *ad libitum* access to food and water for the 12-week duration of the study (Fig. 1a). All procedures were performed in accordance with the United Kingdom’s Animal (Scientific Procedures) Act 1986 (ASPA).

**Figure 1:**
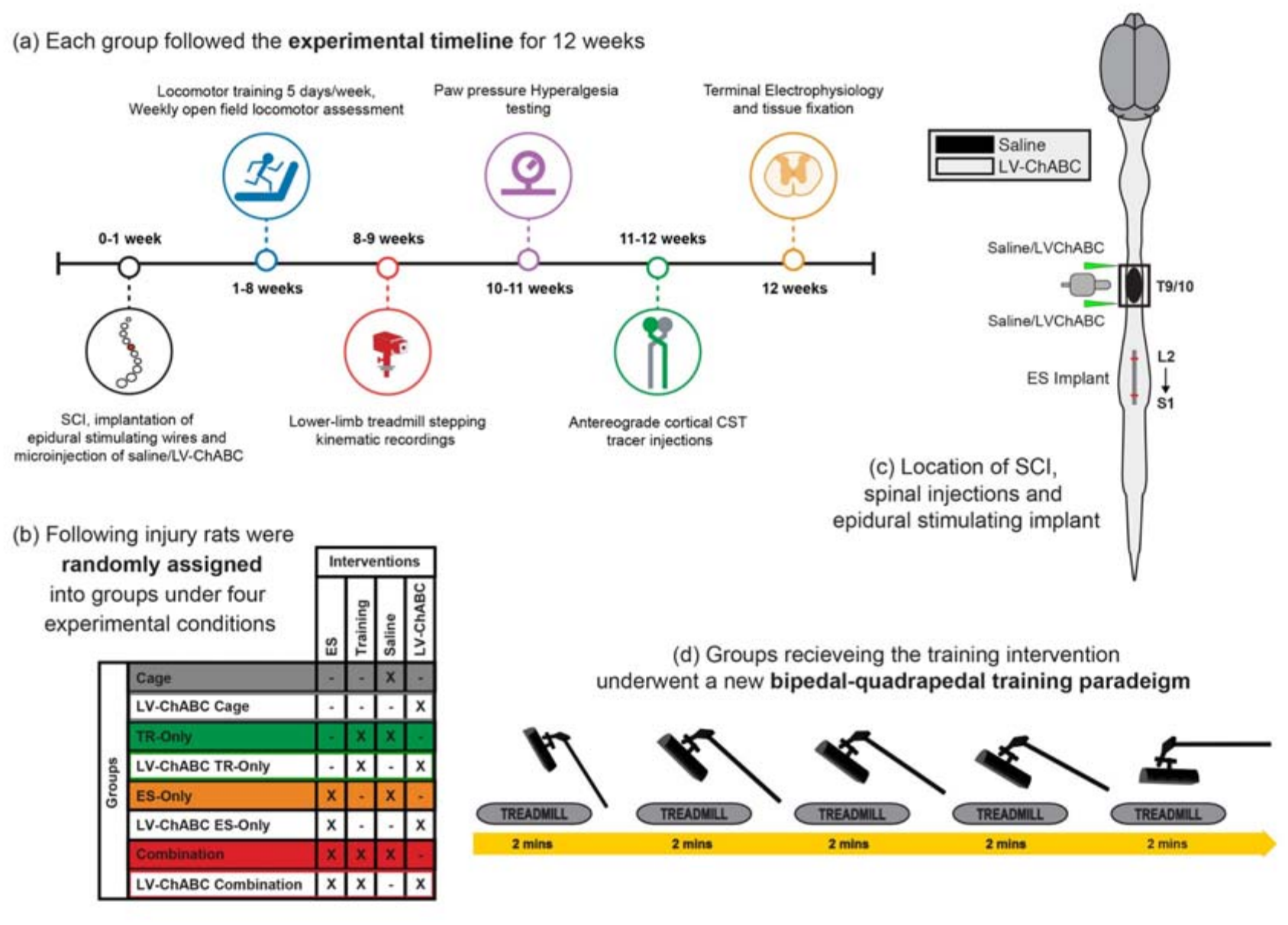
(a) Experimental timeline. Abbreviations: Epidural Stimulation (ES), Treadmill trained (TR), Lentiviral Chondroitinase (LV-ChABC). (b) Schematic outlining all 8 groups in the study including treatment with Saline (solid blocks)/LV-ChABC (open blocks) and intervention of TR/ES. (c) Diagram of injury/implantation. (d) Bipedal to quadrupedal stepping regime was used to ensure animals experienced both bipedal and quadrupedal practice during training sessions

### LV-Chondroitinase production

The ChABC gene was produce<u>d</u> as previously described by Bartus et al., 2014 and subcloned into a lentiviral vector by Penn Vector Core (University of Pennsylvania). Providing an integrating self-inactivating vector pseudotyped with VSV-G. The viral titre was 1.51×10^10^ genome copies per millilitre (GC/ml) determined by real-time PCR.

### Surgical procedures

Animals were anaesthetized with inhaled isoflurane (5% in O_2_ for induction and 1-2% for maintenance in O2 for the duration of the procedure) via a face mask, shaved, sterilised and positioned on a heated mat to maintain temperature throughout the surgery. To begin, a dorsal midline incision was made from ∼T4 to ∼S5, fascia and muscle were reflected from vertebral levels required for laminectomies. Partial laminectomies were performed at vertebral levels T9/10 (contusion site), T12/13 (epidural implant) and L2 (epidural implant). Additionally, a second incision was performed on the midline of the skull; the underlying connective tissue was cut away and the skull cleaned. Rats then received a 250 kdyn severe (Scheff et al., 2003) midline contusion injury at segment T9/10 using the Infinite Horizon impactor (Precision Systems & Instrumentation, Lexington, KY, USA). Immediately after contusion injury, rats received intraspinal injections (2 x 1 μl, injected approximately 1 mm rostral and 1 mm caudal to the injury site) of saline or LV-ChABC. Injections were made through pulled glass capillaries (for Nanolitre 2010 ID 0.530 mm +/-25 μm, OD 1.19 mm +/-50 μm, WPI) with a tip diameter of ∼20 μm (Fig. 1c). The glass capillary was first lowered vertically into the spinal cord 2 mm and then raised 0.5 mm before infusion of 1 μl saline or LV-ChABC at a rate of 200 nl/min for 5 min; The capillary was left in place for a further 5 minutes before being retracted to allow for widespread absorption. This location was chosen based on previous literature demonstrating the positive effects of ChABC in SCI (Bradbury et al., 2002; Garcia-Alias et al., 2009).

### Implantation

Wires connected to a 16-channel Amphenol connector (MCS-16-SS; Omnetics, Minneapolis, MN, USA) were passed subcutaneously from the skull incision out to the back incision. Teflon coated stainless steel wires (AS632, Cooner Wire, Chatsworth, CA, USA) were passed under the spinous processes caudal to laminectomy sites and above the Dura at T9 and T12/13. Teflon was pulled over the distal end of the wire to prevent conduction from this portion and a small notch was produced (∼1cm from the end and ∼1mm in size) by cutting away the Teflon and exposing the stainless-steel conductor inside. The notch was positioned in line with the midline of the exposed spinal cord facing the dorsal aspect over segments L2 and S1. The wires were then secured in place with small sutures (Ethilon 9.0, Ethicon) either side of the notch to the spinal dura. A common ground wire was also inserted into the paravertebral muscle with ∼1 cm of the distal end exposed and sutured into place.

Once all wires were secured into place, four screws (0-9.0 × 3/32; Otto Frei, USA) were anchored to the skull to support the placement of the connector onto the head. The screws and connector were then fixed into place using a cold cure dental acrylic (Simplex Rapid; Kemdent, Swindon, Wiltshire, UK) shaped smooth with no sharp edges. One suture (Ethilon, 5.0, Ethicon) was then used to close any open incision left at the back of the head. Paravertebral muscles were sutured together (Vicryl, 5.0, absorbable sutures, Ethicon) before the skin was sutured (Ethilon, 5.0, Ethicon) and animals were given saline (5 ml subcutaneously), pain relief (0.015 mg/kg, Vetagesic®, subcutaneously) and antibiotic (2.5 mg/kg, Baytril®) for 3 days post-surgery.

### Stimulation Protocol

Individual stimulation parameters were observed 1-week p.i. Stimulation was delivered via the external Amphenol connector secured to the skull of the animal. This connector was attached to a custom cable (CW5962; Cooner Wire, Chatsworth, CA, USA) coupled to a stimulation unit (S88X stimulator; Astro-Med®, Inc. Grass instruments, Middleton, WA, USA) via an isolation unit (SIU-V Isolation unite; Astro-Med®, Inc. Grass instruments, Middleton, WA, USA). Continuous rectangular pulses (200 μs in duration at 40 Hz, no delay) were delivered to the dorsal surface of the spinal cord (above spinal segments L2 and S1) (Ichiyama et al., 2005; Ichiyama et al., 2008b). In this study, voltage thresholds refer to the amount of stimulation required to produce muscle contraction of the hindlimb/s assessed by palpation of the hindlimb by the experimenter. Thresholds were recorded for responses to stimulation in both normal (L2-S1) and reverse polarities (S1-L2).

### Treadmill Training

Rats were positioned in an upper body harness via a custom-made jacket used to position rats in both bipedal and quadrupedal positions over the treadmill belt and provide body weight support (BWS) without restricting hindlimb movement (Robomedica; Irvine, CA, USA). In every training session, BWS was altered to ensure that rats were able to weight bear onto the treadmill belt and extensively move their hindlimbs without interference from the trunk. Distributed practice locomotor training (10 min stepping - 10 min rest – 10 min stepping) bipedal-to-quadrupedal (20 min/day, 5 days/week) was conducted 1-week p.i. This form of practice is thought to reduce fatigue and improve overall learning and as our goal of the training was to encourage as much movement of the hindlimbs as possible this technique achieved that (Denny et al., 1955; Bourne and Archer, 1956; Lee and Genovese, 1989; Marsh et al., 2011). A bipedal-to-quadrupedal stepping regime was undertaken due to findings from our pilot study, indicating that rats trained only in the quadrupedal position attempt fewer steps (reaching speeds of 5-9 cm/s) with their hindlimbs when forelimbs are contacting the treadmill belt compared to rats trained with the bipedal-to-quadrupedal regime (Fig. 1d). This way, animals can practice stepping in both orientations and are forced to use hindlimbs for the majority of the session.

### Weekly behavioural assessment

Hindlimb function was assessed weekly using the Basso Beattie and Bresnahan (BBB) open field locomotion rating scale (Basso et al., 1995). Briefly, rats were placed into a flat, circular volume (90 cm in diameter) with a rough surface and hindlimb function was analysed for 4 min. At the end of the test, a score for each hindlimb was taken and an average of both was calculated. The BBB scale grades rats’ hindlimb movements from 0 (no indication of movement) to 21 (coordinated stepping with parallel paw placement, toe clearance and trunk stability).

### Kinematics

Three-dimensional motion capture recordings (100 Hz) of treadmill locomotion were made using 6 infrared cameras and one video camera (Vicon motion systems, UK). We placed reflective markers (2 mm) above specific bi-lateral bony landmarks: elbows, wrists, spine, iliac crests, hips, knees, ankles, foot and toes on shaved skin (Fig. 4d). We then used Vicon nexus 7.3 software (Vicon motion systems, UK) to collect and process three-dimensional coordinates of the markers moving through space. A model was then assigned to the frame of the animal assigning segments to analyse *post-hoc* how the separate segments interacted with each other. Once all data points were assigned, data were first exported for processing in MATLAB. We captured 3 trials at treadmill speed 7 cm/s of bipedal stepping without stimulation present. From this, we calculated characteristics of stepping including step height, step length, consistency of steps and pattern analysis.

In order to evaluate differences in step kinematics we performed a method of data reduction known as Principal Component analysis (PCA). PC analyses was conducted for all kinematic gait variables per individual rat gait cycles (43 variables; Fig. 2). This orthogonal correlation method adjusts the mean of the data to 0 and the standard deviation to 1 enabling us to visualise the level of variation between these variables. Three components (PC1, PC2, PC3) were extracted as these accounted for over 50% of the total variance with the greatest correlation of variables. Factor loading was then extracted, to identify the level of correlation of variables in each component (factor loading bar Fig.2). This process allows us to identify the variables with the greatest factor loading. Once these are identified we interpret the intent of this clustering. For example, PC1 has the greatest factor loading of 24.1% and the variables with the greatest loading are highly associated with features of coordinating stepping and range of motion (ROM). When further examined 3D plots representing the distance between data points clustered in the PCA scores, we can see the clear separation the weight of the regression used to generate the scores between treatment groups.

**Figure 2:**
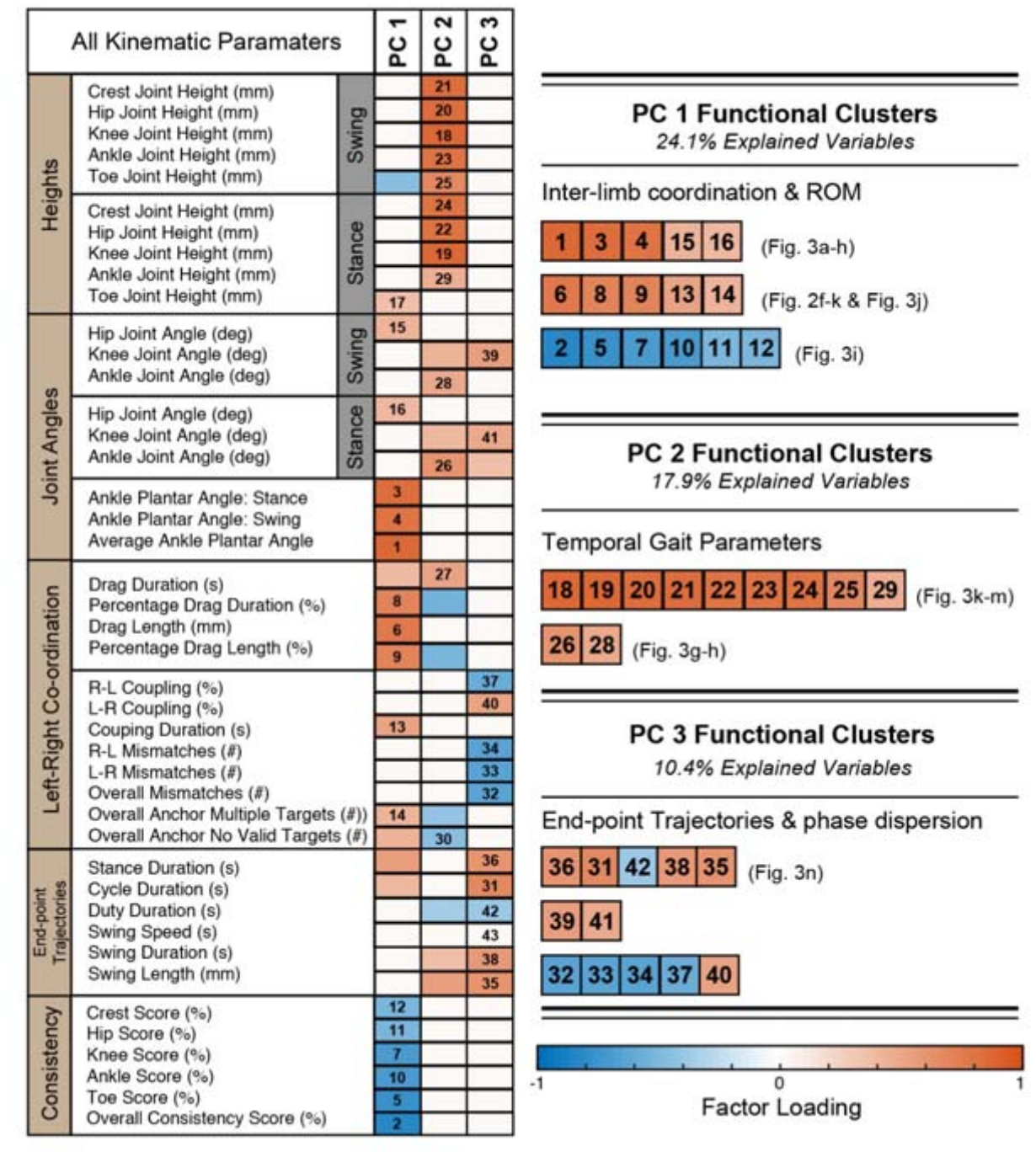
Principal component analysis factor loading. The table above illustrates the level of factor loading (value>0.3) of each kinematic variable on each component (PC1-3). The scale bar indicates the amount of correlation from negative (−1; Blue) to positive (1; Red). Variables with dense factor loading in each component were then regrouped and assigned to functional clusters.

### Paw pressure test

Mechanical nociceptive pain threshold analysis was conducted 8 weeks p.i. Paw pressure was used as a measure of mechanical sensitivity of animals after injury, implantation and training. The Ugo Basile Analgesy-meter (Ugo Basile, Comerio, VA, Italy) applies an increasing mechanical force (g) to the dorsal surface of the hind paws until the animal withdraws its paw (Santos-Nogueira et al., 2012). Briefly, the animal’s hind paw was placed onto a platform and a blunt probe was placed onto the dorsal surface of the paw. Pressure was applied to the dorsal surface of the hind paw by a weight travelling at a steady rate along the analgesy-meter scale. When the animal withdraws its paw, the test is ceased and the point on the scale is recorded. Once animals were comfortable with the task, withdrawal thresholds were recorded for three valid trials. If at any point the animal showed struggle the test was not counted. Results were calculated based on the weight of the slider and the increment reached on the scale.

### Cortical tracing with biotin dextran amine (BDA)

Unilateral tracing was performed in the right hemisphere only to spare the left hemisphere for electrophysiological recordings at week 12. Animals were anaesthetized with inhaled isoflurane (5% in O_2_ for induction and 1-2% in O2 for the duration of the procedure) shaved and sterilised before being placed on a heated mat to maintain temperature and sustained under anaesthetic in a stereotaxic frame for the duration of the surgery. A midline incision on the head and skin was pushed back to reveal the landmarks of the skull. Using a drill bit, six burr holes were made at the coordinates. (anteroposterior (AP), mediolateral (ML) and dorsoventral (DV)). These coordinates were based on the previous mapping of the rat motor cortex. Once the holes were made 1 μl of BDA was injected over 5 minutes and left for a further 5 minutes for ultimate absorption.

### Electrophysiological recordings

Recordings were performed at 12 week p.i. electromyographic (EMG) recording was conducted for both forelimb and hindlimb. Forelimb EMG was conducted as a control to show that motor evoked potentials (MEPs) for forelimb response were still present after a thoracic injury. Animals were then inducted with isoflurane, the head, right forearm and right hindlimb were shaved and sterilised with ethanol (**Intact** *n* = 5. **Saline;** Cage *n* = 1, ES Only *n* = 3, TR Only *n* = 2 and Combination *n* = 3. **LV-ChABC;** Cage *n* = 5, ES Only *n* = 4, TR Only *n* = 5 and Combination *n* = 5). Animals were then anaesthetised with ketamine (200 mg/kg, s/c) and maintained on ketamine alone (80 mg/ml, s/c) throughout the course of the experiment and body temperature was controlled with a temperature-controlled heating blanket. Once animals were unresponsive to eye blink reflex and pedal reflex, a midline head incision was made to locate bregma. A craniotomy was conducted over the left motor cortex (∼10 mm ML and ∼13 mm AP) and the dura was removed with a 26-gauge needle. Ensuring that the brain was kept moist with mineral oil, recording wires attached to syringe needles were gently inserted into the right wrist extensor (digitorum communis) and the right hindlimb flexor gastrocnemius (GS). A bipolar hook electrode was used to stimulate sites on the motor cortex; EMG responses were recorded in response to stimulation. Stimulation responses were filtered (5-1000 Hz), amplified and recorded (CED) for analysis using Spike2 software. Square-wave monopolar stimulating pulses of 5, 15-20 and 45 ms duration were used to determine the minimum threshold to produce EMG response. Post hoc analysis was conducted on 5 sweeps per trial; sweeps were rectified, smoothed and filtered to produce qualitative results of forelimb and hindlimb muscle response to cortical stimulation.

## Tissue processing and Immunohistochemistry (IHC)

### Tissue preparation

Following terminal recordings, rats were transcardially perfused with 4% paraformaldehyde in 0.1 M phosphate buffer. Vertebral columns containing the spinal cords of animals were harvested and post-fixed overnight (4% PFA). Spinal cords were dissected out of the vertebral column and cryoprotected in sucrose (30% in PBS) for at least 48 h. The injury site and lumbar spinal tissue was further dissected (∼ 35 mm of the spinal cord with the lesion epicentre in the centre to ensure entire lesion and the penumbral region remained together) and frozen in optimal cutting temperature compound (OCT; Leica Biosystems). A cryostat (1850; Leica Biosystems) was then used to cut both injury sites using a Cryojane tape transfer system (Leica Biosystems) to retain the morphology. Transverse serial sections (−18°C, 25 µm) of Lumbar tissue was used for all IHC analyses in this study.

### Lesion Site Analysis

Chondroitin-4-Sulphate (C-4-S) antibody recognises an epitope present on CSPGs exposed by ChABC–digestion. To visualise this a tyramide signal amplification (TSA) plus protocol was performed on transverse slide mounted sections of the lesion volume. Cryojane slide mounted sections of the lesion site were first quenched for 20 min in 0.3% hydrogen peroxide to abolish endogenous peroxidase activity and then blocked in amplification specific blocking buffer (TNB) for 30 min. Slides were then incubated in primary antibody ant-C-4-S (1:5000, MP) for 1 hour at room temperature, washed three times in amplification specific wash buffer (TNT) (3 x 5 min) and incubated in anti-mouse HRP (1:400, Perkin Elmer) for a further 30 minutes. Slides were then incubated in TSA plus working solution (1:75, TSA Plus fluorescein, Perkin Elmer) for 10 min at room temperature. Slides were then washed three times in TNT buffer (3 x 5 min) before an additional quench in 0.3% hydrogen peroxide for further co-staining. Slides were incubated in primary antibody rabbit anti-GFAP (1:5000, Dako) 10% NDS: TNB overnight at room temperature. Slides were then washed three times and incubated in complimentary antibody donkey anti-rabbit Alexa Fluor® 555 (1:500, Invitrogen) for 2 h before a final wash and coverslipped with Fluoromount-GTM mounting medium (SouthernBiotech). Slide mounted serial spinal sections were then analysed at 1 mm intervals throughout the lesion site using 20x magnification (Plan-Apochromat 20x/0.8; LSM 880, Carl Zeiss) tile scan images of transverse sections. Individual images were processed using Adobe Photoshop to isolate: 1) total area of transverse section, 2) area of cavity and 3) intensity of staining in red (GFAP) and green (C-4-S) channels. Once images were prepared, they were analysed using custom scripts in MATLAB (Math Works, Natick, USA).

### BDA Analysis

To visualise traced fibres from the cortical BDA tracer injections, slides selected from rostral, caudal, lesion epicentre tissue, brainstems and L3 spinal cords were analysed using a biotinylated tyramide signal amplification protocol. Cryojane slide mounted sections of the lesion site were first quenched for 20 min in 0.3% hydrogen peroxide to remove endogenous peroxidases and then blocked in TNB buffer for 30 minutes. Sections were then incubated in Avidin/biotin-ABC (VectorLabs) for 30 minutes in TNB and then washed three times in TNT buffer. Sections were then incubated in streptavidin-HRP (1:100, Perkin Elmer) for 30 min and then washed three times in TNT buffer. Sections were then incubated in biotinylated tyramide (1:75, Perkin Elmer) for 10 min and then washed three times in TNT buffer. Finally, sections were incubated in ExtrAvidin**®** FITC (1:500, Sigma) for 30 min and then washed three times in TNT buffer and coverslipped with Fluoromount-GTM mounting medium (SouthernBiotech). Axon density was then quantified in pyramidal tracts of BDA-labelled brainstem sections imaged using 20x magnification (Plan-Apochromat 20x/0.8; LSM 880, Carl Zeiss) and in spinal white matter tracts (dorsal column, dorsolateral and ventral CST; Fig. 6) with ImageJ particle analysis software. Grey matter axon crossings were then measured at 6 parasagittal planes and an axon index was calculated as the number of fibres counted in the spinal cord relative to the number of labelled axons present in the left brainstem pyramid.

### 5-HT Analysis

Three free floating transverse spinal cord sections (L5) for each animal were washed three times in 1X PBS and incubated at 4 °C in anti-ChAT (Goat; 1:500, Millipore), 10% normal donkey serum (NDS; Sigma-Aldrich) in 0.2% phosphate buffered saline with Triton-X (PBST). This solution was then changed after 24h to further incubate sections in a combination of anti-5HT (Rabbit; 1:15,000, Immunostar) and anti-ChAT (Goat; 1:500, Millipore) in blocking solution for a further 24h (48h total incubation time). Sections were then washed (3 × 10 min; 1X PBS) and incubated in complementary secondary antibodies donkey anti-Goat Alexa Fluor® 488 (1:500; Invitrogen), donkey anti-Rabbit Alexa Fluor® 555 (1:500, Invitrogen) for 2 h. Finally, sections were washed (3 × 10 min; 1X PBS), mounted on slides and coverslipped with Fluoromount-G™ mounting medium (SouthernBiotech). 5-HT-labelled lumbar sections were then imaged using 40x magnification (Plan-Apochromat 20x/0.8; LSM 880, Carl Zeiss). Tile scans of both ventral horns 5-HT-labelled fibres contacting ChAT positive motoneurons. 5-HT boutons in close apposition to ChAT positive motoneurons were counted manually using Carl Zeiss Zen software. These counts were then normalised to the % Spared area of 5-HT white matter tracts in the ventral horns at the lesion epicentre.

### PNN Thickness

Free-floating transverse spinal cord sections (L5) were incubated for 48 h at 4 °C in anti-ChAT (1:500, Millipore), 10% normal donkey serum (NDS): 0.2% phosphate buffered saline with triton-X (PBST). Sections were then washed three times in 1X PBS and incubated in WFA (1:500, Sigma) for 2 h. Sections were then washed three times in 1X PBS and incubated in complementary secondary antibodies donkey anti-goat Alexa Fluor® 488 (1:500, Invitrogen), donkey anti-goat and streptavidin pacific blue™ (1:250, Invitrogen) for 2 h. Sections were then washed three times in 1X PBS, mounted on slides, coverslipped with Fluoromount-GTM mounting medium (SouthernBiotech) and imaged with an oil-immersion 40x objective lens (Plan-Apochromat 40x/1.4; LSM 880, Carl Zeiss). Lumbar spinal alpha motoneurons were identified as positively labelled for choline acetyltransferase (ChAT) and be located within the ventral horn. All motoneurons displaying a nucleus in each section were analysed. For PNN quantification, the mean thickness of PNNs surrounding ventral horn motoneurons (ChAT+) was calculated by subtracting the radius calculated from the area encompassing both motoneuron and PNN from the radius calculated from the motoneuron area. PNNs were visible as tightly and intensely stained areas, clearly distinguishable with WFA.

### VGLUT1 VGAT ChAT

Free-floating transverse spinal cord sections (L5) were incubated and blocked for 48 h at 4 °C in anti-ChAT (1:500, Millipore), 10% NDS:0.2% PBST before the addition of rabbit anti-VGAT (1:2500, SYSY) and guinea pig anti-VGLUT1 (1:10,000, Millipore) and left overnight 4 °C. Sections were then washed three times in 1X PBS and incubated in biotinylated-anti-guinea pig (1:500, Vector Lab) for 2 h. Sections were then washed three times in 1X PBS and incubated in complementary secondary antibodies donkey anti-goat Alexa Fluor® 488 (1:500, Invitrogen), donkey anti-rabbit Alexa Fluor® 555 (1:500, Invitrogen) and streptavidin pacific blue™ (1:250, Invitrogen) for 2 h. Finally, sections were washed three times in 1X PBS before being mounted on slides, coverslipped with Fluoromount-GTM mounting medium (SouthernBiotech) and imaged with an oil-immersion 40x objective lens (Plan-Apochromat 40x/1.4; LSM 880, Carl Zeiss). Images were obtained from every single ventral L5 motoneuron (ChAT+ neurons in ventral horn) displaying a clear nucleus for analysis. The mean diameter and perimeter of motoneurons were measured using Carl Zeiss Zen Software and the number of boutons was normalized to motoneuron perimeter.

**Methods Table 1:** List of antibodies used for immunohistochemistry.

|  |  | **Supplier** | **Species** | **Dilution** |
|---|---|---|---|---|
| ***Primary Antibodies*** |  |  |  |  |
| **Anti-ChAT** | Choline acetyltransferase | Millipore | Goat | 1:500 |
| **Anti-GFAP** | Glial fibrillary acidic protein | Dako | Rabbit | 1:5,000 |
| **Anti-VGAT** | Vesicular GABA transporter | SYSY | Rabbit | 1:2,500 |
| **Anti-VGLUT1** | Vesicular glutamate transporter 1 | Millipore | GP | 1:10,000 |
| **WFA** | Wisteria floribunda agglutinin | Sigma | Lectin | 1:500 |
| **Anti-5-HT** | Serotonin | Immunostar | Rabbit | 1:15,000 |
| **Anti-C-4-S** | Chondroitin 4- sulphate | MP | Mouse | 1:5,000 |
| ***Secondary Antibodies*** |  |  |  |  |
| **Anti-goat Alexa Fluor 488** |  | Invitrogen | Donkey | 1:500 |
| **Anti-rabbit Alexa Fluor 555** |  | Invitrogen | Donkey | 1:500 |
| **Streptavidin pacific blue™** |  | Invitrogen |  | 1:250 |
| **Extra Avidin FITC** |  | Sigma |  |  |

### Statistical evaluation

All parametric statistical evaluations were conducted with two-way ANOVA, General linear model (GLM) and repeated-measures ANOVA to determine differences between groups (Cage, TR-Only, ES-Only and Combination) and treatments (Saline and LV-ChABC). If a significant interaction is present, simple main effects were then determined. Due to unequal variance, nonparametric analysis (Kruskal–Wallis test followed by Mann–Whitney U test) was used to assess changes in weekly BBB scores. Post hoc pairwise differences by the LSD test (SPSS). All data are presented as means ± SEM. Threshold for significance was 0.05 and asterisks indicate significance level: *p<0.05, **p<0.01, and ***p<0.001.

## Results

### Lesion size and CSPG digestion

Quantification of lesion volume in serial sections revealed large cavity formation (cavity size ∼45 % total cord area) extending over a long distance (+/-7 mm) from the epicentre (Fig. 3a,b). All injury sites were markedly atrophied chronically after lesion was induced as previously described for this severity of injury (Shinozaki et al., 2016). There was no reduction in cavity size between the different treatments or expression of GFAP (Fig. 3c, d). We assessed the level of CSPG digestion by quantifying C-4-S stub-staining using immunohistochemistry. In the epicentre, there was a significant main effect for treatment (F (1,40) = 24.502, p < 0.001, ANOVA) with LV-ChABC treated rats displaying significantly greater C-4-S immunolabelling. Interestingly, we also observed a significant synergistic interaction between training and treatment (F (1,49) = 4.263, p = 0.045, ANOVA), but not ES (F(1,49) = 0.785 p = 0.381, ANOVA), indicating that locomotor training reduced the expression of this sulfation pattern after the contusion injury.

**Figure 3:**
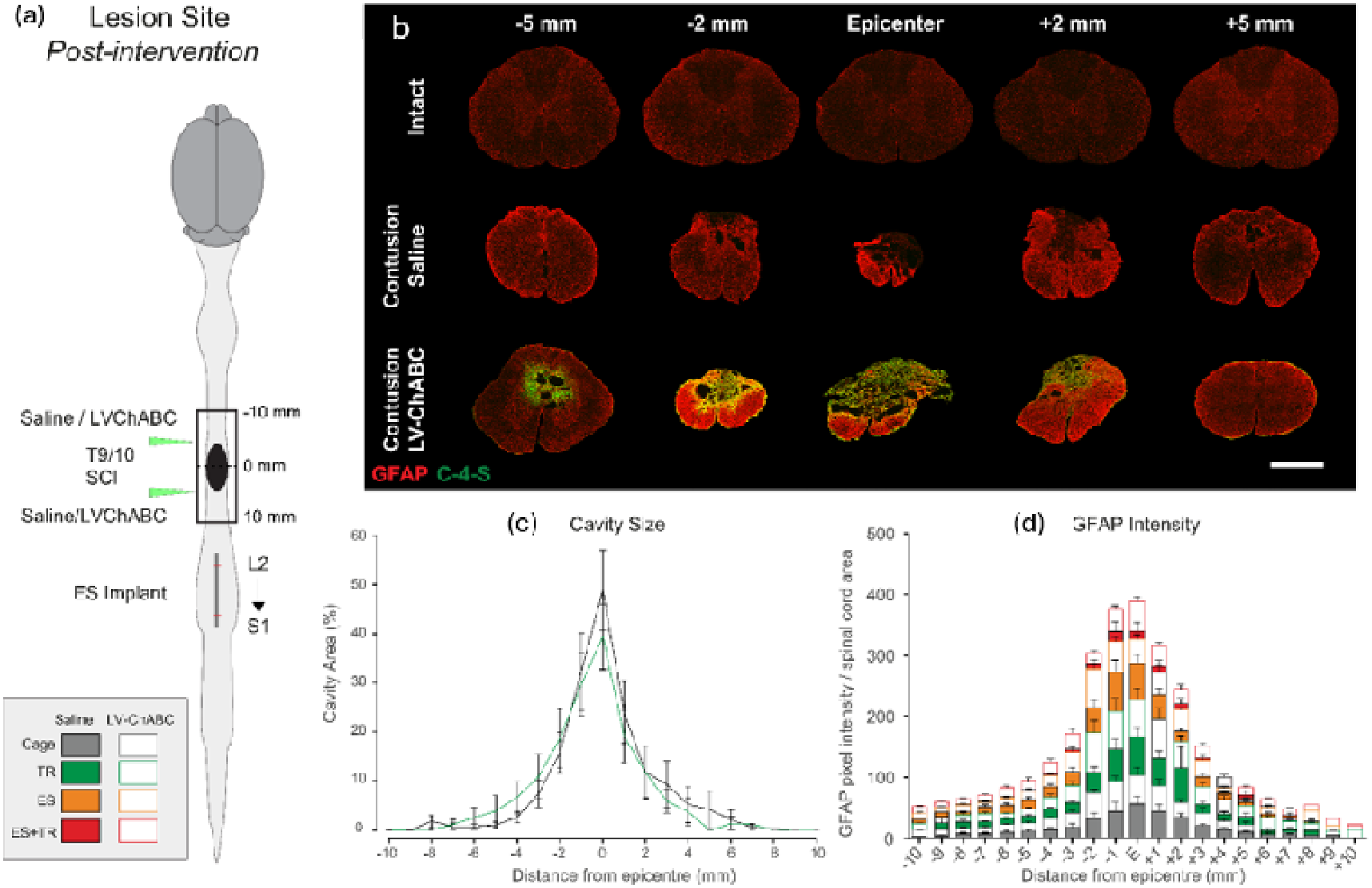
Chronic anatomical characteristics of severe SCI and LV-ChABC delivery. (a) schematic of lesion site with rostral and caudal regions analysed (b) Severe contusion injury at T9/10 GFAP (red) and C4S (green) immunohistochemistry of transverse spinal cord sections. (c) Cavity size quantification was unaltered by LV-ChABC treatment and/or any intervention (p<0.001, Factorial ANOVA). (d) distribution of GFAP immunohistochemistry intensity. Histograms are presented as means ± SEM. Scale bar in (a), 200 µm; legend indicating filled bars for saline and non-filled bars for LV-ChABC.

### Spinal Stimulation enhanced open field locomotor performance

Severe contusion injury resulted in rats being unable to support any weight on their hindlimbs. A gradual increase in open field locomotor function was observed from 0 – 8 weeks post injury (WPI) in all groups (F (7,111) p<0.0001; Friedman’s ANOVA; Fig. 4a). Saline injected groups (solid lines; Fig. 4a) presented measurable differences at 3, 4 and 5 WPI (p<0.05; Kruskal-Wallis test; Fig. 4a). Specifically, at 3 and 4 WPI the Saline-Combination group showed increased ability in functional stepping compared to the Saline-Cage control group (p=0.042 and p=0.047 respectively; adj. Bonferroni; Fig. 4a). Conversely, there was a delay in the separation in stepping ability observed in the LV-ChABC injected groups (dashed lines; Fig. 4a). Here, at 7 and 8 WPI LV-ChABC-Combination groups had greater mobility than LV-ChABC-ES-Only (p=0.032 and p=0.041 respectively; Kruskal-Wallis test; Fig. 4a). Interestingly, the animals of the LV-ChABC-ES group performed the worst in the open field, with a significant reduction in open field performance compared to Saline-ES-Only at 5, 6, 7 and 8 WPI (respectively p>0.05; p=0.03; p=0.055; p=0.019; Mann-Whitney U test; Fig. 4a) with a large proportion of animals unable to plantar weight bear during stance when stationary by 8 WPI and none recovering weight-bearing coordinated steps.

**Figure 4:**
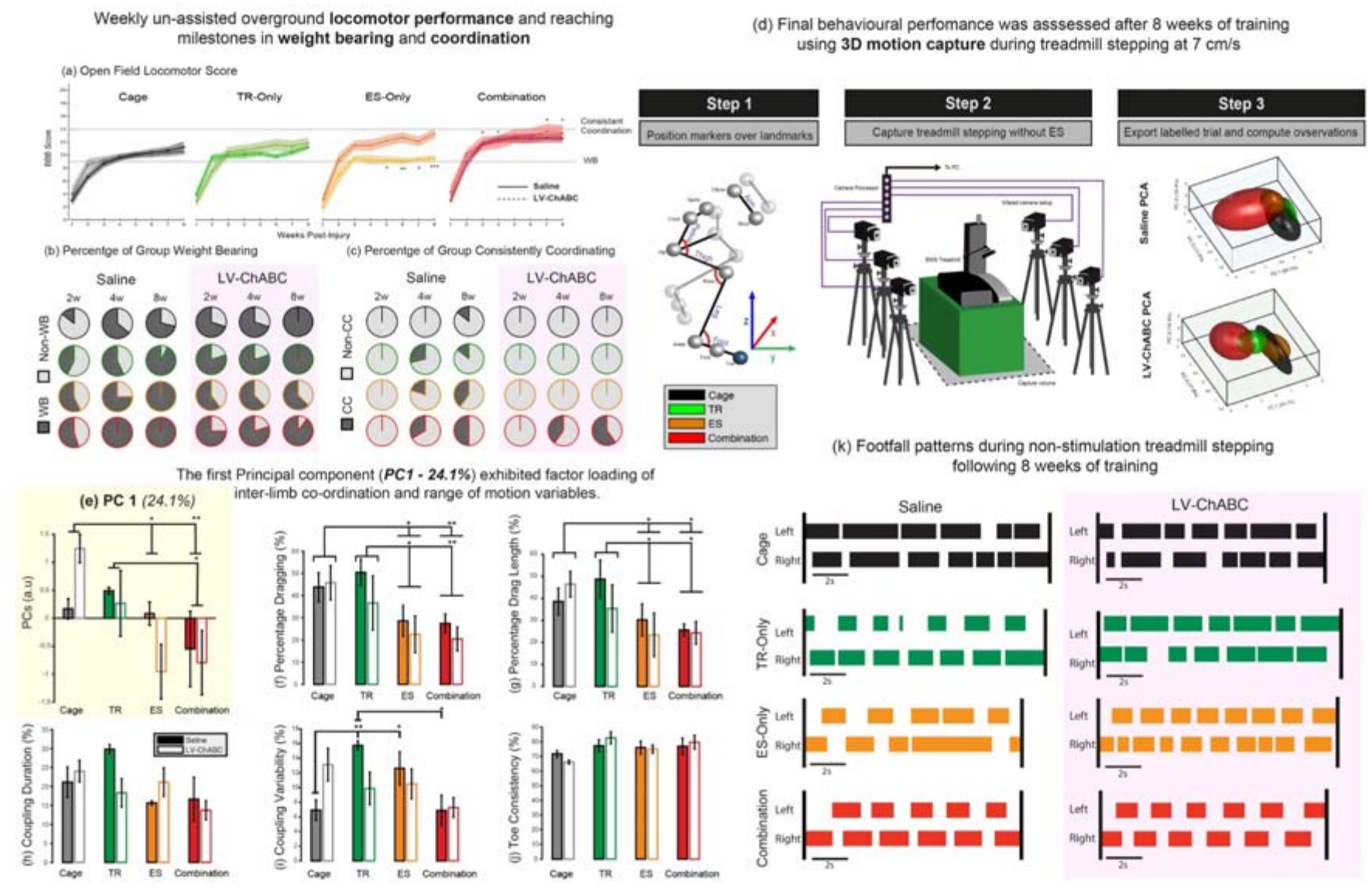
(a) Acute Basso Beatie and Bresnahan (BBB) scores show a similar deficit across all groups. Gradual improvement over time was observed within the first 2 weeks post-injury in all groups and the largest improvement overall, was seen in both the combination and LV-ChABC-combination groups (grey lines indicate scores of; 9 = plantar placement with weight support instance; 14 = consistent stepping and FL-HL coordination. (b) Percentage of each group able to weight bear (WB) at 2 weeks, 4 weeks and 8 weeks post-injury. (c) Percentage of each group able to consistently coordinate (CC) at 2 weeks, 4 weeks and 8 weeks post-injury. (d) Data capture and analysis steps showing a representative stick diagram of trajectories tracked and the capture volume setup with Vicon infrared cameras and treadmill belt. This process permits us to assess the factor loading of principal components (PC) analysis from 43 kinematic parameters during BWS treadmill stepping. Here, Elliptical fitting (Mean±SD fitting) of PCs, separating plots into saline and LV-ChABC illustrates differences in the distribution of PCs. (e-j) Histograms representing factors loading in PC 1 and its associated functional cluster including (f)Percentage dragging, (g) drag length, (h) coupling duration, (i) coupling variability (Simple main effects-One-way ANOVA) and (j)Toe consistency. (k) reconstructed footfall patterns illustrating coordination of right and left hindpaw placements during stepping. Histograms are presented as means ± SEM, Asterisks indicate significance level: *p<0.05, **p<0.01, and ***p<0.001.

Changes at functional milestones of the BBB scale (Basso et al., 1995) indicated that the percentage of animals reaching the ability to weight bear in stance (BBB 9) or coordinate forelimb and hindlimb steps (BBB 14) was highly affected by treatments (Fig. 4b-c). For instance, 100% of the groups receiving ES intervention alone were fully weight-bearing by 8 weeks (Fig. 4b); however, when ChABC was administered only groups **NOT** receiving ES reached 100% full weight bearing by 8 weeks (p<0.0001, Fig. 4b). Regarding the number of rats achieving higher functional recovery in the BBB scale, only the LV-ChABC-Combination group was able to reach coordination by 8 weeks (Fig. 4c). None of the other groups treated with LV-ChABC recovered to this level, whereas in all saline groups some percentage of rats achieved these scores. Overall, both Saline-Combination and LV-ChABC-Combination demonstrated the greatest recovery in the open field tests.

### Step kinematics were positively modified by treatments

After 8 weeks of training, we further analysed step kinematics with rats placed in a bipedal position (Fig. 4d) without electrical stimulation. To identify distinct patterns of treadmill stepping, all kinematics parameters (43 parameters examined) were evaluated using principal components (PC) analysis. Three principal components were identified (PC 1-3) and the degree of factor loading on each component was assessed. These loadings were then sorted into functional clusters to relate them to certain gait characteristics (Fig. 4d) where PC1 identified variables associated with inter-limb coordination and range of motion (ROM), PC2 was associated with temporal gait patterns and PC3 was associated with end-point trajectories and phase dispersions. 3D ellipsoid plots were produced from factor scores (Mean ± SD) to emphasise the distinct separation between Combination and Cage control groups following LV-ChABC (Fig. 4d) and saline treatment. This separation is most noticeable in PC1 (*x-axis* Fig. 4d) where distinct correlation identified parameters associated with joint angles and coordination. PC 1 explained the highest variance (24.1%) with standardised variance scores indicating which experimental groups are largely contributing to this factor loading in PC1 (Fig. 4e).

This component is largely associated with variables of inter-limb coordination and ROM illustrated in Figures 4&5. Dragging of the toes, during the swing phase, is commonly observed after SCI in rats even when suspended in body-weight support systems. We observed that ES reduced both percentage of the step cycle spent dragging (p=0.001, Fig. 4f) and length of drag in step cycle (mm) (p=0.005, Fig. 4g) independent of LV-ChABC treatment or training. Additionally, both left-right coupling duration (*p=0.07 group trend*; Fig. 4h) and left-right coupling variability (p=0.017, Fig. 4i) were improved in animals receiving an ES intervention (ES Only and Combination) reducing variability in the interlimb relationship between Left-Right coupling during stepping (Fig. 4k). Furthermore, the footfall patterns of steps during bipedal stepping (Fig. 4k) demonstrate the improved coordination in both Combination groups (Saline/LV-ChABC) when compared to all other groups.

**Figure 5:**
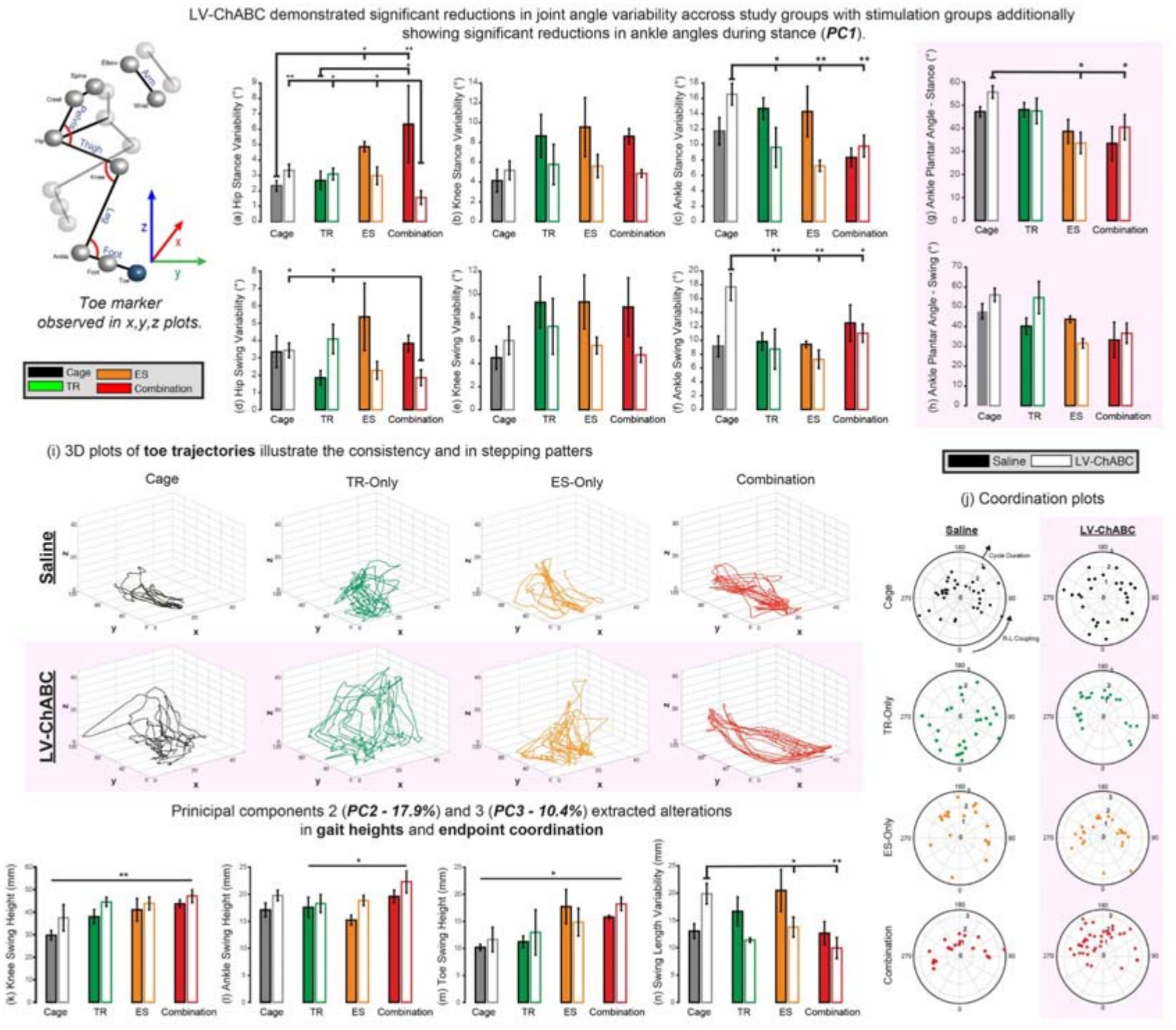
(a-f) Histograms representing Joint angle variabilities of the hip, knee and ankle in stance and swing phases and (g-h) Ankle plantar angle during stance and swing phases during stepping associated with the greatest level of factor loading in PC1. This is illustrated by (i) Toe trajectories tracked and 3D space plots of the during stepping relative to x, y,z in addition to (j) Polar coordination plots indicating interlimb coordination based on coupling of left-to-right hindlimbs during the cycle duration (180° out of phase; 0° in-phase). Histograms representing PC 2 and its associated functional cluster highly associated with gait height including swing height of the (k) knee, (l) ankle and (m) toe. Final Histogram representing the final PC 3 and its associated functional cluster highly associated with endpoint trajectories of (n) Swing length variability (Simple main effects One-way ANOVA). Histograms are presented as means ± SEM, Asterisks indicate significance level: *p<0.05, **p<0.01, and ***p<0.001.

Additional features of ROM associated with PC1 marked reduced dispersion in specific joint angle variability (Fig. 5a-h) and consistency of steps. This can be visualised in the 3D trajectory plots of the tracked toe marker during stepping relative to x, y, z (Fig. 5i). Variables associated with temporal gait features were represented in PC2 (17.8% variance explained). PC2 identified specific movement control parameters affected by LV-ChABC. The LV-ChABC-Combination animals displayed greater knee (compared to cage, p=0.007, Fig. 5k), ankle (compared to TR, p=0.033, Fig. 5l) and toe height during swing (compared to cage, p=0.03, Fig. 5m) reflecting adequate clearance of the foot during stepping. This was accompanied by toe spatial consistency (p=0.032; Fig. 5j), showing greater consistency of placement of the toe during step cycles and further indicative of endpoint-trajectories and phase dispersion represented in PC3 (10.4% variance explained), as an overall reduction in swing length variability (compared to LV-ChABC-Cage, p=0.015, Fig. 5d). This indicates greater reproducibility of the swing phase in the LV-ChABC-Combination group (p=0.043, LV-ChABC), which can be visualised in Figure 5i-j.

### Evaluation of descending corticospinal control

To assess the role of descending control from the corticospinal tract (CST), we conducted both terminal electrophysiological assessments and anterograde tracing from the motor cortex. Rats were injected with BDA 2 weeks prior to terminal electrophysiology assessments. Surprisingly, we observed a complete absence of hindlimb motor evoked potentials (MEP) when stimulating the motor cortex and recording from gastrocnemius m. (Fig. 6a). Not only were MEPs absent, but unlike intact rat cortices, the forelimb representation on the motor cortex had shifted into the areas associated with hindlimb control (Fig. 6b). These electrophysiological results were confirmed using histological analysis of anterogradely traced CST fibres in and around the lesion area (Fig. 6c-g, white matter tracts (WM) and grey matter crossing (GM)), where there was no CST axonal crossing or descent at the epicentre and caudal to the lesion (Fig. 6f-g). Although, rostral to the lesion there was an overall increase in fibres descending through the white matter (p=0.007, Fig. 6d) and axonal crossings in the grey matter (p=0.014, Fig. 6e) in LV-ChABC all groups, this growth was unable to enter nor traverse the lesion itself.

**Figure 6:**
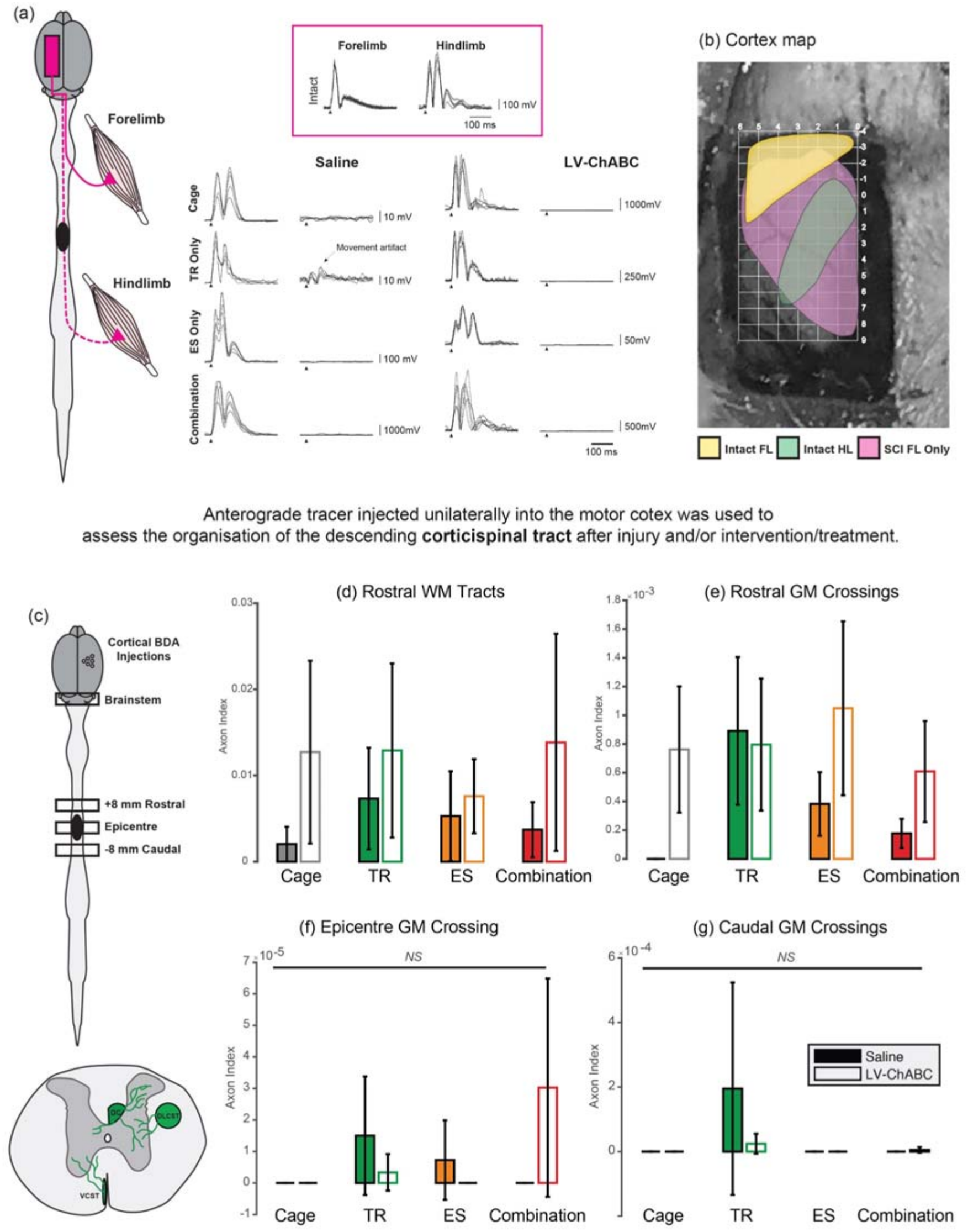
Chronic remodelling of spinal circuitry. (a) Contralateral stimulation of the motor cortex (sites in b) and recording in the forelimb and hindlimb muscles demonstrated a lack of CST connection to hindlimb circuitry shown in representative EMG traces for each group where (b) cortical stimulation sites of intact animals that produces forelimb (yellow) and hindlimb (green) and stimulation sites of experimental animals that responded with forelimb only flexion (pink). This was confirmed with anterograde tracing from the cortex with quantification of axonal crossing in the thoracic spinal cord normalised to axonal number in the brainstem. (c). There was an overall increase in the density of descending CST in the rostral white matter (d) tracts (WM) including: Dorsal column tract (DC), Dorsolateral tract (DLCST) and the ventral tract (VCST) and (e) fibres crossing into the spinal gray matter (GM) rostral to lesion (Kruskal-Wallis). Whereas, the total number of GM crossing fibres in spinal sections at the epicentre (f) and 8mm caudal (g)to the epicentre displayed minor not significant (NS) crossings indicating a lack of CST regenerating or sprouting through the lesion and caudal to it. (Kruskal-Wallis test; p>0.05).

### Plasticity in segmental spinal circuitry

We next investigated the expression of serotonin (5-HT) in the lumbar cord since the source of spinal 5-HT is thought to originate almost exclusively from brainstem nuclei (Bowker et al., 1981; Jordan et al., 2008). Even though 5-HT labelling in the ventral horn was not statistically different between groups (Fig. 7a), we observed a correlation between 5-HT appositions to ventral motoneurons and final BBB score (p<0.001, R-value 0.585, Fig. 7c), suggesting a positive relationship between greater number of 5-HT contacts and behavioural performance. Interestingly, when we specifically analysed serotonergic contacts on motoneurons, LV-ChABC treatment had greatly decreased the number of closely apposed 5-HT boutons on motoneuron soma, particularly in TR and ES groups (p=0.05, Fig. 7b). It is worth mentioning that we did not administer 5-HT agonists with ES during training even when done in the past by us and others (Gerasimenko et al., 2007; Ichiyama et al., 2008b; Ichiyama et al., 2008a; Courtine et al., 2009; van den Brand et al., 2012; Asboth et al., 2018; Kathe et al., 2022).

**Figure 7:**
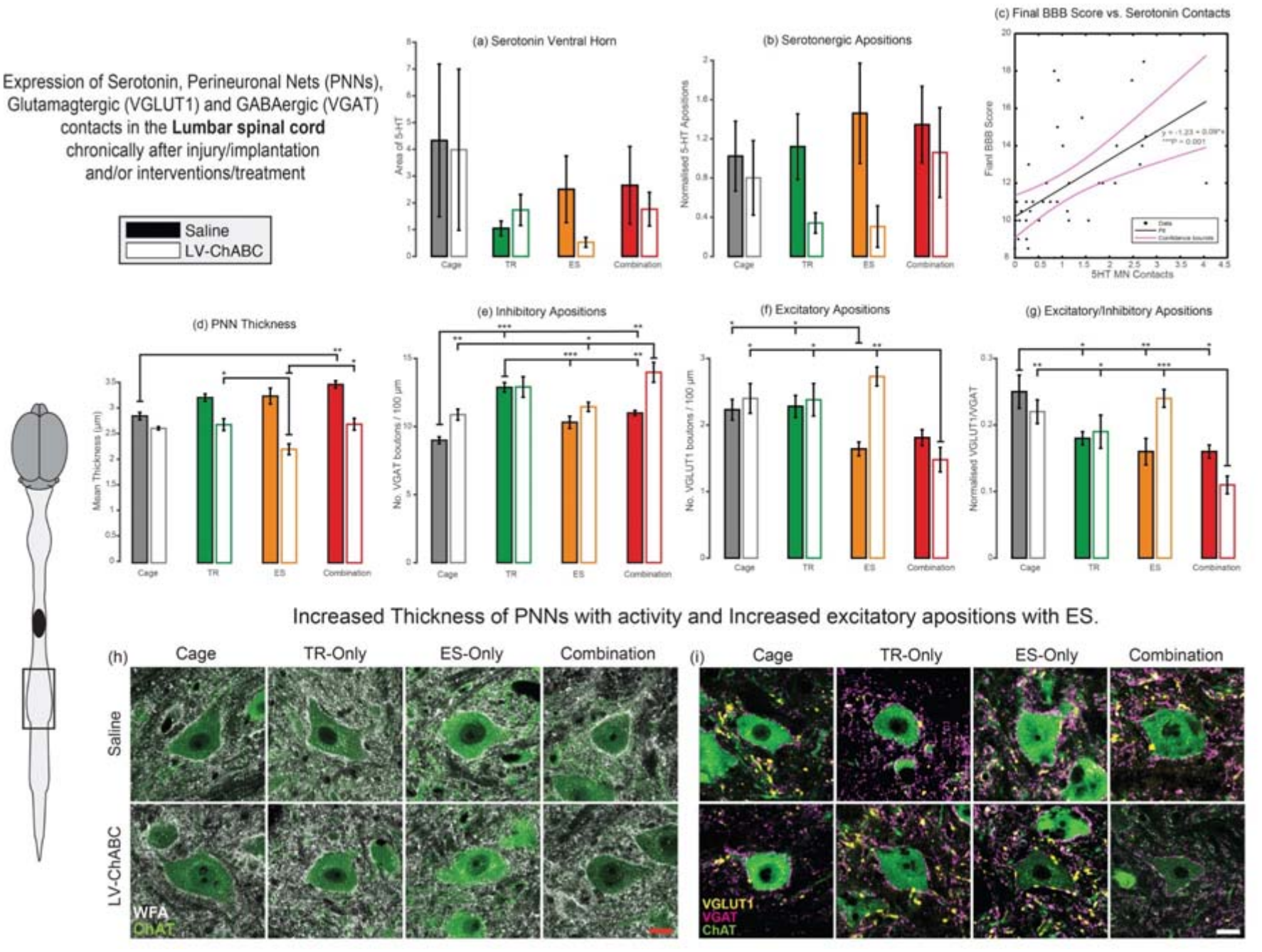
In the lumbar spinal cord (L5) changes surrounding ventral motoneurones indicated. (a) Expression of serotonin in the ventral horn (b) number of serotonergic appositions were reduced with LV-ChABC treatment and with LV-ChABC treatment and (c) a correlation analysis revealed a subtle relationship between number of serotonin appositions and final behavioural score (***p<0.001). (d) the thickness of PNNs structures increased overall with activity and decreased with LV-ChABC treatment. Alteration in (e) GABAergic and (f) glutamatergic boutons in close apposition to ChAT+ive cell somas and when expressed as a (g) ratio a balance of excitatory/inhibitory contacts of observed in the combination groups. Data are presented as means ± SEM, Asterisks indicate significance level: *p<0.05, **p<0.01, and ***p<0.001. Scale bars in (d&e), 20 µm.

Extensive changes in lumbar circuitry have been shown to occur when an injury is followed by locomotor training (Ichiyama et al., 2006; Petruska et al., 2007; Al’joboori et al., 2020). Interestingly, when performing statistical analysis of PNN thickness, excitatory (VGLUT1) synaptic appositions, inhibitory (VGAT) synaptic appositions, and the ratio of VGLUT1/VGAT, a significant interaction between treatments (Saline/LV-ChABC) and groups (Cage/TR/ES/Combination) was observed, indicating the effects of LV-ChABC greatly differ depending on the group. Due to this interaction, we further investigated these variables with simple main effects within treatment sets (outlined below).

We observed an increase in PNN thickness around lumbar motoneurons (L5) in the saline treated Cage group (Saline-Cage) compared to Saline-Combination (p<0.002, Fig. 7d). The addition of LV-ChABC largely reduced PNN thickness in LV-ChABC-ES (worst behavioural performers) when compared to LV-ChABC-TR (p=0.005, Fig. 7d), and LV-ChABC-Combination (p=0.002, Fig. 7d). As PNNs have been implicated in the control of synaptic plasticity (Moon et al., 2001; Bradbury et al., 2002; Pizzorusso et al., 2002; Zhao et al., 2011; Sorg et al., 2016), this finding is consistent with this hypothesis as all LV-ChABC groups demonstrated greater potential for plasticity. A decrease in Ia afferent (VGLUT1^+^) excitatory terminals, in apposition to ventral motoneuron somata (L5), was also observed in Saline-ES compared to Saline-Cage (p=0.031, Fig. 7f) and -TR (p<0.01, Fig. 7f). LV-ChABC-Combination showed the greatest reduction in VGLUT1 appositions in comparison to LV-ChABC-Cage, -TR and -ES, (p<0.001, p=0.001, p<0.001, Fig. 7f). In sharp contrast, LV-ChABC-ES (worst locomotor behaviour) had significantly more VGLUT1 contacts (*average no. of appositions per soma = 2.73*, Fig. 7f). This was consistent with the increased plasticity in rats receiving LV-ChABC and ES treatment, leading to an atypical increase in the number of Ia afferent inputs onto lumbar ventral motoneurons. This effect was not observed in the LV-ChABC-TR group, where training potentially “guided” the plasticity towards the formation of functional pathways.

The number of inhibitory terminals (VGAT) in close apposition with spinal motoneuron somata were also evaluated. VGAT expression was significantly increased in both Saline and LV-ChABC-Combination groups in comparison to cage controls (p=0.01 and p<0.001, respectively Fig. 7e). However, when we observe this as a ratio of excitatory/inhibitory (VGLUT1/ VGAT), it is apparent that groups with a combination of ES and locomotor training display an overall equilibrium of excitatory and inhibitory inputs compared to Cage controls (Saline: p=0.033, LV-ChABC: p<0.001, Fig. 7g), whereas, the worst performers in the open field (Cage and LV-ChABC-ES Only) express a higher proportion of excitatory inputs to inhibitory (*average no. = 0.24*, Fig. 7g). This excitatory shift of the balance could be causing a hyperexcitability in the lumbar spinal cord preventing LV-ChABC-ES-Only animals from regaining adequate stepping (*visualised in* Figs. 4a and 5i).

## Discussion

We report the unprecedented recovery of locomotor function following a severe contusion injury to the thoracic spinal cord with a combination treatment of LV-ChABC and daily locomotor training with spinal epidural stimulation. Combined treated (LV-ChABC and Locomotor training under ES) animals recovered non-assisted weight-supported, coordinated stepping, whereas untreated animals remained unable to consistently produce weight supported steps. Previously, strategies combining rehabilitation and other plasticity enhancing interventions following SCI (Garcia-Alias et al., 2009; Ichiyama et al., 2009; Maier et al., 2009; Chen et al., 2017) adopt mild injury models that produce limited recovery of function. Although we have demonstrated that ES and TR facilitated weight supported, coordinated stepping ability in completely transected rats, locomotion was only ever elicited under ES and with a controlled body-weight support system (Ichiyama et al., 2005; Ichiyama et al., 2008b; Courtine et al., 2009). By using a similar protocol albeit with a more clinically relevant SCI model, the results herein presented are akin to the recent demonstration that ES and extensive intensive-rehabilitation can also recover locomotor function in people with clinically motor complete (Harkema et al., 2011; Angeli et al., 2018; Gill et al., 2018) and incomplete (Wagner et al., 2018) SCIs. It is worth noting that the majority of the SCI population diagnosed as ‘clinically complete’ have some remaining residual brain influence on spinal functions (Dimitrijevic, 1988; Dimitrijevic et al., 1998), which may increase the potential benefit of implementing ES in all SCI classifications.

A considerable functional advantage in non-assisted stepping was detected in weekly open field assessments after injury when ES was combined with daily locomotor training (regardless of Saline/LV-ChABC). This combination group additionally showed positive changes in step kinematics parameters associated with inter-limb coordination, ROM, temporal gait patterns, and endpoint trajectories. This functional advantage was accompanied by synaptic remodelling in the spinal cord and changes in the expression of PNNs surrounding lumbar motoneurons. Activity enhancing interventions (ES and TR) led to an upregulation of PNN thickness indicating that this combination (in the absence of LV-ChABC) modulated spinal networks to improve functional recovery, but paradoxically also increased inhibitory PNNs. We have previously reported an upregulation of CSPGs and PNNs in the spinal cord following exercise training in neurologically intact rats (Smith et al., 2015) and following rehabilitation in SCI rats (Wang et al., 2011). Interestingly, in intact rats, exercise training resulted in down-regulation of PNN thickness in some areas of the brain such as the hippocampus, striatum and cingulate cortex. The mechanisms for these differential effects remain unclear. Consequently, these observations suggest that digestion of inhibitory CSPGs composing PNNs in the spinal cord may facilitate plasticity and the potential for functional recovery.

ChABC has been shown to enhance recovery of specific motor functions following SCI (Bradbury et al., 2002; Garcia-Alias et al., 2009; Wang et al., 2011). Here, we report LV-ChABC downregulated expression of CSPGs throughout the lumbar enlargement as previously reported (Zhao et al., 2011; Bartus et al., 2014), with reduced PNN thickness around motoneurons in all groups. The greatest reduction was observed in the LV-ChABC-ES-Only group, which also displayed the least amount of functional recovery (open field) and increased variability in step characteristics with vast synaptic remodelling. Whereas, the LV-ChABC-combination group also displayed a significant reduction in PNN thickness but maintained a pronounced degree of functional recovery.

Synaptic changes in the lumbar spinal cord suggests ES increases the excitatory drive to ventral motoneurons. The dependency of ES on the function of primary muscle afferents has been demonstrated previously (Lavrov et al., 2008; Takeoka et al., 2014). Computer modelling studies have also shown that ES preferentially activates dorsal roots on the surface of the spinal cord (Capogrosso et al., 2013; Xu et al., 2017; Hofstoetter et al., 2018). Here, we present a vast increase in Ia afferent terminations in our plasticity-enhanced stimulation alone group (LV-ChABC-ES), which is diminished with the addition of physical rehabilitation (LV-ChABC-combination). The fact that LV-ChABC-ES group performed the poorest in the open field and the LV-ChABC-combination group recovered the most strongly suggests that modulation of Ia afferent plasticity by directed locomotor training is necessary for functional improvement whereas delivery of stimulus lacking active engagement from the host can have a detrimental effect.

Additionally, we did not observe any functional or anatomical re-connection of CST with the lumbar spinal cord in any group. This resembles findings in humans (AIS A and B) with chronic SCI treated with ES that were able to regain voluntary control of lower limb muscles with intensive paired training (Angeli et al., 2014). In those experiments, transcranial magnetic stimulation was unable to elicit motor evoked potentials in lower limb muscles both before and after the intervention (without ES present) (Schwab, 2014). It is possible that the rostral CST sprouting connected via interneuronal bypass circuitry to neurones caudal to the lesion (Bareyre et al., 2004; Courtine et al., 2008); however, our electrophysiological evidence did not support such functional re-routing. Asboth et al. (2018) have also demonstrated that, in a severe contusion injury to the thoracic spinal cord, functional recovery was a result of daily locomotor training under ES, 5-HT and dopaminergic agonists and not due to the recovery of CST connections caudal to the lesion. This recovery was mediated by both local spinal changes and descending pathways like the 5-HT and corticobulbospinal tract from the brainstem (Asboth et al., 2018; Kathe et al., 2022).

Critically, we have established for the first time that enhancing plasticity with ES alone and/or ChABC (delivered at the time of injury) is not sufficient to promote substantial recovery following SCI, particularly when the injury is severe. Rehabilitation becomes a fundamental variable to shape the plasticity afforded by ChABC and ES into functional recovery. This is likely to be the case for chronic SCI also where promoting recovery/repair is equally challenging. The findings presented here are a major step forward in understanding which combination of interventions will be required to achieve significant and persistent functional recovery following SCI.

## Acknowledgements

We would like to thank staff at the Bioimaging Facilities at the Faculty of Biological Sciences, Central Biomedical Services from the University of Leeds and Dr. Maria Concepcion Serrano Lopez-Terradas for invaluable feedback on this manuscript.

## Funding

This work was funded by International Spinal Research Trust NRB107, Medical Research

Council MR/K022911/1 and Royal Society RG2010/R2

Centrum excelence v regenerativní medicíně CZ.02.01.01/00/22_008/0004562

